# Does the 5-enolpyruvylshikimate-3-phosphate synthase class correlate with bacterial sensitivity to glyphosate formulation in vitro, or are other mechanisms involved?

**DOI:** 10.64898/2026.12.21.760623

**Authors:** Hanane Zerrouki, Aïcha Hamieh, Linda Hadjadj, Serge Morand, Jean-Marc Rolain, Sophie Alexandra Baron

## Abstract

The 5-enolpyruvylshikimate-3-phosphate synthase (EPSPS) enzyme, the molecular target of glyphosate, is found in plants, bacteria, and fungi. Four EPSPS classes have been described, with class I enzymes showing high glyphosate affinity and sensitivity, while other classes display reduced affinity and varying resistance levels. Although microbial susceptibility to glyphosate has been explored through bioinformatic prediction and in vitro minimum inhibitory concentration (MIC) testing, no previous studies have integrated both approaches.

Here, we combined genomic, bioinformatic, and in vitro analyses to evaluate bacterial susceptibility to isopropylamine salt (IPA) and a glyphosate-based herbicide (GBH). Forty-seven bacterial strains of human and environmental relevance from the DSMZ, CIP, ATCC, and CSUR collections were analysed. MICs were determined according to CLSI guidelines for aerobic and anaerobic bacteria and EPSPS enzymes were classified through whole-genome sequencing.

The lowest MICs (0.003–0.03 g/L for GBH and 0.01–0.125 g/L for IPA) were observed in five Gram-positive strains. The highest MICs (4–8 g/L for GBH and 8–32 g/L for IPA) were found in 14 strains, mainly *Enterobacterales* and *Pseudomonas* species. All strains showed higher MICs for IPA than for GBH. Among the 47 genomes, 22 encoded class I and 21 class II EPSPS, yet no correlation was found between enzyme class and MIC values.

These findings indicate that glyphosate susceptibility cannot be predicted solely from EPSPS classification. Other cellular mechanisms and formulation components influence bacterial responses, emphasising the need to assess both pure and formulated glyphosate and to refine the terminology used to describe microbial activity.

## Introduction

Glyphosate was patented as herbicide in 1971 (US Patent No. 3799758), and its large-scale production began in 1974 (1). After its patent expired in 2000, it became more accessible, which significantly reduced its price (2). This non-selective herbicide quickly became the most widely used and effective herbicide globally (3). Today, glyphosate remains the most used herbicide worldwide, with an annual consumption expected to reach 920 000 tons by 2025 (4).

Glyphosate specifically targets the 5-enolpyruvyl-shikimate-3-phosphate synthase (EPSPS) enzyme in the shikimate pathway. This metabolic pathway, highly conserved in archaea, bacteria, apicomplexans, algae, fungi, and plants, is crucial to produce chorismate, a precursor of aromatic amino acids (phenylalanine, tyrosine, and tryptophan) as well as vitamins such as folic acid and menaquinone (5,6). EPSPS catalyses the reaction between phosphoenolpyruvate (PEP) and shikimate-3-phosphate (S3P) to produce EPSP. Glyphosate acts as a competitive inhibitor, mimicking the carbocation state of PEP and binding to the enzyme to form a stable, non-covalent EPSPS-S3P-glyphosate complex (7). This blocks protein synthesis and leads to the accumulation of toxic intermediate metabolites, causing the death of plants and exposed microorganisms, thus giving glyphosate antimicrobial properties (8).

The enzyme EPSPS has been the focus of extensive gene optimisation research over the years. These efforts aimed to identify EPSPS variants that confer resistance to glyphosate, particularly for their incorporation into genetically modified organisms (GMOs) for bioengineering and biotechnological purposes (7,9–11). Bioinformatic analyses of EPSPS sequences have enabled the classification of organisms as either naturally sensitive or naturally resistant to glyphosate (12). Thus, species containing class I EPSPS sequences (alpha and beta) are considered to be susceptible to glyphosate, whereas those with class II, III, and IV sequences are thought to be resistant (13). In parallel, several in vitro studies have evaluated the glyphosate sensitivity of microorganisms (e.g. (14–20)). However, we found no study correlating both methodologies. Additionally, the few available MIC studies were often difficult to compare due to methodological differences, especially in the use of various glyphosate products.

We addressed this gap by investigating the correlation through a combination of genomic and bioinformatics approaches, alongside in vitro assessment of the MIC for isopropylamine salt of glyphosate (IPA) and GBH across a panel of bacterial species of human and environmental interest.

## Material and methods

### Determination of MIC for IPA and GBH

This study focused on 47 bacterial strains. These strains were sourced from the Deutsche Sammlung von Mikroorganismen und Zellkulturen (DSMZ), the Collection de l’Institut Pasteur (CIP), the American Type Culture Collection (ATCC), as well as the Collection de Souches de l’Unité des Rickettsies (CSUR). All strains were identified using matrix-assisted laser desorption/ionization time-of-flight mass spectrometry (MALDI-TOF) (Microflex®, Brüker Daltonics, Bremen, Germany) (Table 1). The MICs were determined in 96-well plates (Costar®, Kennebunk, ME, USA) using the broth microdilution method, following the guidelines of the Clinical and Laboratory Standards Institute (CLSI), M07-A9, Vol. 29, No. 2 for aerobic bacteria, and M11-A8, Vol. 29, No. 2 for anaerobic bacteria). Due to the poor water solubility of pure glyphosate, IPA salt was used instead. Pure IPA (Combi Blocks Inc, California, USA) was obtained as a solid paste (CAS: 38641-94-0, purity 98%). In addition, a commercial GBH (Radikal; Fitogal, Spain; expiration date: 30/04/2028) was employed, consisting of a concentrated formulation containing 360 g/L IPA. This commercial product also includes a quaternary ammonium compound as a co-formulant, although its exact identity and concentration are not disclosed by the manufacturer. A stock solution of 256 g/L was prepared for both agents. A cation-adjusted Mueller-Hinton broth (CAMHB, Merck KGaA, Darmstadt, Germany) was used for aerobic bacteria, whereas Wilkins-Chalgren broth (Oxoid™/Thermo Fisher Scientific, Basingstoke, UK) supplemented with 5% lysed horse blood, 5 μg/mL haemin, and 1 μg/mL Vitamin K1 was used for anaerobic conditions. MIC was defined as the lowest concentration at which no visible bacterial growth was observed. It was determined both visually and by adding 2,3,5-triphenyl-tetrazolium chloride (TTC, Sigma Aldrich®, St Louis, Missouri, USA), followed by an additional two-hour incubation period to allow for proper MIC reading. The experiment was performed in triplicate and repeated independently.

### Whole-genome sequencing and bioinformatic analyses

The genomes of the 47 bacterial isolates were sequenced using MiSeq technology (Illumina Inc., San Diego, CA, USA) in a paired-end strategy, after DNA extraction using the EZ1 system (Qiagen). Raw reads were assembled using Unicycler (version 0.4.8) following a quality check with FASTQC (Galaxy Version 0.74). The assembly quality was subsequently evaluated using QUAST (Galaxy Version 5.2.0) before annotating the genome with PROKKA (Galaxy Version 1.14.6). EPSPS protein sequences were classified using the EPSPSClass web server (https://ppuigbo.me/programs/EPSPSClass/). Alignment of the EPSPS sequences was performed using Muscle (MEGA version 11). A phylogenetic tree was then generated with FastTree (version 2.1.10) and visualised using Itol (version 6.8.1). Phylogenetic analysis was performed using 52 EPSPS protein sequences from 51 bacterial strains, including 47 strains analysed in this study (one of which harbours two distinct EPSPS classes) and four reference strains retrieved from the ppuigbo EPSPSClass database, representing each known EPSPS class: Class I (accession number Q9KRB0), Class II (Q83E11), Class III (CAR82018.1), and Class IV (CCK29908.1).

In parallel, the BLASTp tool was employed to search for the three genes associated with glyphosate degradation: the *gat* gene (GenBank accession: AX543338.1) encoding glyphosate acetyltransferase (GNAT), the *gox* gene (GenBank accession: GU214711.1) encoding glyphosate oxidoreductase, and the *thiO* gene (GenBank accession: KC831746.1) encoding glycine oxidase.

### Statistical analysis

MICs values for the IPA salt and the GBH were first assessed for normality using the Shapiro-Wilk test. Because both GBH and IPA MIC distributions significantly deviated from a normal distribution (*P* < .05), non-parametric statistical methods were applied. Differences in MIC distributions among EPSPS classes were examined using the Kruskal-Wallis test, while Spearman’s rank correlation was used to quantify the association between GBH and IPA MIC values. All hypothesis tests were two-sided, and statistical significance was defined as an α level of 0.05 (*P* < .05). Analyses were performed in RStudio (Posit Software, PBC, Boston, MA, USA).

## Results

### MIC values of GBH and IPA across tested strains

Among the 47 strains analysed, the lowest MICs were observed in five Gram-positive bacterial strains, including *Lactiplantibacillus plantarum, Corynebacterium propinquum*, and three *Streptococcus* spp., with values ranging from 0.003 g/L to 0.03 g/L for GBH and from 0.01 g/L to 0.125 g/L for IPA. The highest MICs, ranging from 4 g/L to 8 g/L for GBH and 8 g/L to 32 g/L for IPA, were observed in 14 strains, primarily from the *Enterobacterales* order and *Pseudomonas* species. Notably, *Pseudomonas aeruginosa* and *Klebsiella aerogenes* isolates exhibited high MICs of 16 g/L for GBH and between 16 g/L and 64 g/L for IPA. MIC values between 0.25 g/L and 2 g/L for GBH and 2 g/L to 8 g/L for IPA were found in 14 strains, encompassing Gram-positive and Gram-negative bacteria. For Gram-positive strains, such as *Bacillus subtilis, Enterococcus casseliflavus, Enterococcus faecalis, Enterococcus faecium, Enterococcus hirae, Staphylococcus aureus*, and *Streptomyces cattleya*, MICs ranged from 0.5 g/L to 1 g/L for GBH and 2 g/L to 4 g/L for IPA. Among Gram-negative non-fermenting bacilli, except for *Brevibacterium paucivorans* that had a MIC of 0.25 g/L for GBH and 2 g/L for IPA, MICs ranged between 1 g/L to 2 g/L for GBH and 4 g/L to 8 g/L for IPA for *Achromobacter xylosoxidans* (n=2), *Acinetobacter baumannii, Burkholderia cenocepacia*, and *Ochrobactrum pseudogrignonense* isolates. All bacterial strains demonstrated higher MICs to IPA as compared to GBH (Figure 1). The mean IPA/GBH ratio was 4.64 (median 4; IQR 4-4), indicating that IPA MICs were on average ≈ four-fold higher than GBH MICs. Statistical analysis showed a strong positive correlation between GBH and IPA MICs (Spearman’s ρ = 0.97; p ≈ 3.46 × 10□^2^□), indicating that strains with increased resistance to GBH also tended to exhibit higher resistance to IPA.

**Figure.**
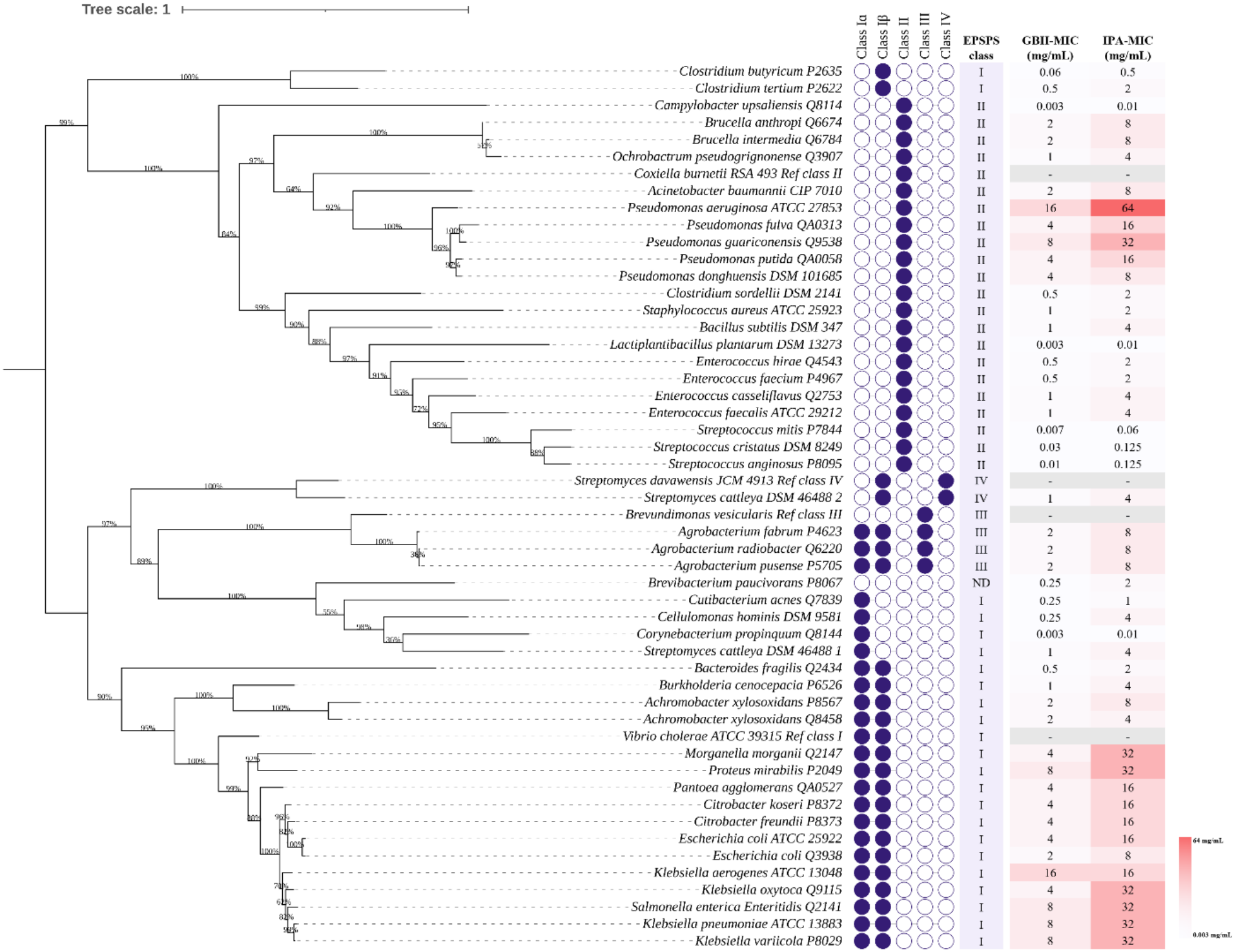
Phylogenetic tree of 52 EPSPS protein sequences from 51 bacterial strains, including those from the 47 strains from this study and four reference strains from the ppuigbo EPSPSClass database (https://ppuigbo.me/programs/EPSPSClass/). The tree was constructed using the maximum-likelihood method implemented in FastTree, based on multiple sequence alignment of EPSPS protein sequences. Associated datasets, from left to right: a presence/absence matrix of class-specific amino acid markers, where blue dots indicate presence (score = 1) and white dots indicate absence or partial presence (score < 1); EPSPS class assignment (ND: not determined); and minimum inhibitory concentration (MIC) values, in mg/mL, for glyphosate-based herbicide (GBH) and isopropylamine salt (IPA).

### Genomic support of glyphosate resistance

The classification of EPSPS enzymes from the 47 isolates was as follows: 22 enzymes (from 22 isolates) belong to class I, 21 to class II, three to class III, one to class IV (in a *Streptomyces cattleya* isolate carrying both class I and IV EPSPS), and one enzyme from *B. paucivorans* was unclassified. Most enterobacterial strains (n=12) carrying a class I EPSPS displayed MICs exceeding 4 mg/L for the GBH and 16 mg/L for IPA, while strains carrying the class II gene, such as *Lactobacillus plantarum* and *Streptococcus mitis*, had very low MICs (IPA 0.01 g/L, GBH 0.003 g/L) and (IPA 0.06 g/L, GBH 0.007 g/L), respectively. Statistical analysis revealed that there were no significant differences in GBH (H = 4.66, p = 0.324, η^2^ = 0.016) or IPA MICs (H = 5.10, p = 0.277, η^2^ = 0.026) among EPSPS classes. Finally, none of the genes known to be involved in glyphosate degradation (*gat, gox, thiO*) were identified in the genomes of any of the 47 isolates analysed.

## Discussion

As reported in the literature, this study highlights that EPSPS classes I and II are found the most in bacteria, whereas classes III and IV are rarer (12). However, no genes encoding known glyphosate-degrading enzymes (such as *gat, gox*, or *thiO*) were detected in these genomes, suggesting that glyphosate is not used as a source of either carbon or nitrogen in these isolates and is a rare mechanism of resistance to glyphosate in bacteria.

We observed an increased bacterial MIC to glyphosate in its IPA form compared to the GBH formulation, with a median MIC of 6 g/L for IPA (IQR, 2-16 g/L). In contrast, the median MIC for GBH was 2 g/L (IQR, 0.5-2 g/L). This suggests that the adjuvants present in GBH formulations, although often considered as “inert and inactive” may significantly impact microorganisms (21–23). In our case, the manufacturer did not disclose the specific adjuvant used in the GBH formulation, which could have serious consequences for the environment, the organisms exposed to it, and even the users of these pesticides. This lack of transparency raises further concerns about potential environmental and health impacts (21).

Our results also revealed that enterobacteria, despite possessing a class I EPSPS enzyme, are among the most resistant to both IPA and GBH. This capacity to grow in the presence of high glyphosate concentrations could be attributed to additional mechanisms, such as the structure of their outer membrane, which limits the entry of toxic molecules, or the diversity of their efflux pumps, which actively expel various compounds, including pesticides (24). Bacteria have a predominance of efflux pumps from the Resistance-Nodulation-Division (RND) superfamily, which are primarily found in Gram-negative bacteria and are involved in pathogenesis, virulence, and stress response, as well as the well-known function of antimicrobial resistance (25,26).

In a same way, *Pseudomonas* spp. isolates showed growth under significantly higher glyphosate concentrations than other bacteria carrying class II EPSPS enzymes. *Pseudomonas* spp. are also known for their highly developed efflux systems, including multiple efflux pumps. For example, twelve RND superfamily systems capable of secreting antibiotics or antimicrobial products have been functionally described in these species and other efflux pump families (27). This suggests that glyphosate resistance is not solely dependent on the EPSPS enzyme class and can also be enhanced through efflux pump overexpression and synergistic action with other resistance mechanisms (25).

Although class II EPSPS are generally associated with glyphosate resistance, some strains have shown inhibition at lower glyphosate concentrations than class I EPSPS carriers, strengthening the hypothesis that other intrinsic or external (environmental) factors influence this ability to grow under glyphosate selective pressure. This sensitivity could be due to the absence of other resistance mechanisms, such as efflux pumps, or to disruptions in genetic regulation affecting EPSPS expression. Additionally, laboratory culture conditions differ from environmental conditions and may impact the enzyme’s efficiency, while unknown metabolic or structural factors could also play a role (28).

It is challenging to compare glyphosate MIC data across studies due to the absence of standardised procedures and the often-incomplete reporting of formulation compositions (16). Additionally, different definitions of resistance co-exist in the literature, including those based on bioinformatic analyses (12), on EPSPS kinetic enzymatic evaluation (29,30), and on MIC measurements (15,16,31). The absence of established reference MICs is another limit to distinguishing susceptible and resistant isolates.

Our study highlights the need to standardise the terminology surrounding glyphosate resistance, which can lead to confusion in the literature. It would be more appropriate to use the term “affinity” for studies focused solely on the EPSPS enzyme and “sensitivity” or “resistance” for studies involving microorganisms. This distinction is critical, as interest on the impact of glyphosate and GBHs on microbial biodiversity and bacterial sensitivity is increasing.

The strength of this study lies in its combined approach, analysing bacterial sensitivity to glyphosate through EPSPS classification and integrating genomic analysis with MIC testing for GBH and IPA. While this work represents a valuable step forward in understanding bacterial responses to glyphosate, future research should include a broader range of bacterial species and explore non-EPSPS-related resistance mechanisms, such as efflux pumps and degradation pathways.

## Funding source

This work was supported by a grant from the French Government managed by the National Research Agency under the “Investissements d’avenir (Investments for the Future)” programme with the reference ANR-10-IAHU-03 (Méditerranée Infection), by the Contrat Plan Etat-Région and the European ERDF IHUPERF funding.

## Conflict of interest statement

The authors declare that they have no competing interests.

## Data availability

The data presented in this study are publicly available in NCBI GenBank under accession numbers (accession process undergoing)

## Acknowledgment

We would like to thank Mr. Fellag Mustapha for kindly providing the *Enterococcus casseliflavus* strain Q2753 and Mr. Ndour Ousmane and Mr. Sokhna Chekh for providing the *Pseudomonas putida* strain QA0058.

## CRediT authorship contribution statement

Hanane Zerrouki: Data curation, Investigation, Formal analysis, Writing – original draft

Aïcha Hamieh: Data curation, Investigation, Formal analysis, Writing – original draft

Linda Hadjadj: Methodology, Writing – review and editing

Serge Morand: Supervision – Writing - review and editing

Jean-Marc Rolain: Supervision, Writing – review and editing

Sophie Alexandra Baron: Conceptualization, Methodology, Writing – review and editing

## Notes

### Competing Interest Statement

The authors have declared no competing interest.

